# “Multiomic profiling of ReNcell VM differentiation reveals regulatory genome remodeling and prioritizes candidate effector genes for neuropsychiatric and behavioral traits”

**DOI:** 10.64898/2026.12.13.773423

**Authors:** Joe B. Faryean, Stephanie M. Lewkiewicz, Natalia Tulina, Alessandra Chesi

## Abstract

Genome-wide association studies (GWAS) have identified numerous loci associated with neuropsychiatric and behavioral traits, but the regulatory mechanisms and effector genes underlying these associations remain difficult to resolve. Here, we generated an integrated transcriptomic and regulatory genomic resource in ReNcell VM, an expandable human ventral midbrain neural progenitor line that differentiates into neurons with dopaminergic and GABAergic features. Using RNA-seq, ATAC-seq, and Hi-C, we characterized changes in gene expression, chromatin accessibility, and three-dimensional genome organization during neuronal differentiation. RNA-seq revealed a transition from proliferative progenitor-associated programs toward neuronal differentiation and synaptic function, accompanied by increased transcriptional similarity to human brain tissues, including substantia nigra. ATAC-seq identified extensive regulatory remodeling, with differentiation-associated accessibility gains preferentially occurring in distal genomic regions rather than at gene promoters. Hi-C revealed largely conserved A/B compartment and TAD organization, accompanied by changes in focal chromatin interactions. Integrating TF footprint enrichment in promoter-associated accessible regions with gene expression and inferred motif activity identified candidate transcriptional regulators and revealed differentiation-associated changes in their expression and inferred regulatory activity. We applied these regulatory maps to interpret GWAS loci for attention-deficit/hyperactivity disorder (ADHD), obsessive-compulsive disorder (OCD), and risk tolerance. Stratified LD score regression revealed distinct patterns of heritability enrichment across differentiation states, with significant enrichment in promoter-connected regulatory regions for all three traits. Integrating GWAS-associated variants with ATAC-seq, Hi-C, and RNA-seq prioritized 84 candidate effector genes in undifferentiated cells and 50 in differentiated cells, supported by both promoter accessibility and gene expression. Notably, across all SNP–gene assignments, more than 80% implicated genes other than the nearest annotated gene. At the risk-tolerance-associated *PHC2* locus, coordinated changes in chromatin accessibility, promoter contact frequency, and gene expression illustrated the value of convergent regulatory evidence. Together, these findings establish an integrated regulatory resource in a tractable human neuronal model for prioritizing candidate regulatory variants, effector genes, and mechanisms underlying neuropsychiatric and behavioral GWAS associations.

## INTRODUCTION

Neuropsychiatric and behavioral traits arise from complex interactions among genetic risk, neurodevelopmental processes, and circuit-level regulation. Attention-deficit/hyperactivity disorder (ADHD), obsessive-compulsive disorder (OCD), and risk tolerance are genetically complex traits with substantial polygenic contributions, involving neural circuits that contribute to attention, compulsivity, motivation, and risk-related decision making. Genetic studies have implicated midbrain dopaminergic neurons in ADHD ^1^, striatal dopamine receptor-expressing neurons in OCD ^2^, and glutamatergic and GABAergic neurotransmission in risk tolerance ^3^. Together, these findings implicate diverse neuronal populations and regulatory programs relevant to dopamine-modulated and GABAergic neural circuits.

Genome-wide association studies (GWAS) have identified numerous loci associated with ADHD, OCD, risk tolerance, and related behavioral phenotypes, but translating these associations into biological mechanisms remains challenging. A central limitation of GWAS interpretation is that most associated variants fall outside protein-coding regions. These noncoding variants may act through gene regulation, but identifying their target genes is difficult. The sentinel SNP reported at a GWAS locus is not necessarily the causal variant; rather, it tags a set of linked variants in linkage disequilibrium, any of which may influence regulatory activity. In addition, assigning variants to the nearest gene can be misleading because enhancers and other cis-regulatory elements may act over long genomic distances and can bypass nearby genes to regulate more distal promoters ^4,5^. Together, these challenges highlight the importance of integrating GWAS associations with cell-type-specific regulatory information to prioritize candidate effector genes.

Human neural models offer a tractable approach for studying regulatory mechanisms that are difficult to access directly in primary human brain tissue. ReNcell VM is an immortalized human ventral midbrain neural progenitor cell line that can be expanded in culture and induced to differentiate into neuron-like cells with dopaminergic and GABAergic features ^6^. Its ventral midbrain origin and neuronal differentiation potential motivated us to use ReNcell VM to investigate regulatory programs potentially relevant to ADHD, OCD, and risk tolerance. Previous studies have characterized cellular and proteomic changes during ReNcell VM differentiation ^7,8^, but the accompanying genome-wide changes in chromatin accessibility, three-dimensional genome organization, and their relationship to gene regulation have not been comprehensively defined.

Here, we generated an integrated regulatory map of undifferentiated and differentiated ReNcell VM cells using RNA-seq, ATAC-seq, and Hi-C. We characterized changes in transcriptional programs, chromatin accessibility, and three-dimensional genome organization during neuronal differentiation and integrated transcription factor binding-site enrichment, gene expression, and inferred motif activity to identify candidate transcriptional regulators. We then used stratified LD score regression to evaluate the enrichment of ADHD, OCD, and risk-tolerance GWAS heritability in accessible regulatory regions and applied the integrated multi-omic dataset to prioritize candidate regulatory variants and effector genes at associated loci. Together, these analyses establish a genomic resource for investigating regulatory genome remodeling during neuronal differentiation and generating testable hypotheses about the regulatory mechanisms underlying neuropsychiatric and behavioral GWAS associations.

## RESULTS

An overview of the study is shown in **Fig. 1A**. ReNcell VM cells were differentiated for 14 days using a protocol adapted from Song et al. ^8^, following withdrawal of growth factors from the culture medium. By day 14, differentiated cells exhibited extensive neuritic networks (**Fig. 1B**). Immunofluorescence staining at day 14 revealed expression of the neuronal marker MAP2 and tyrosine hydroxylase (TH), consistent with the acquisition of neuronal and dopaminergic-associated features (**Fig. 1B**).

**Figure 1.**
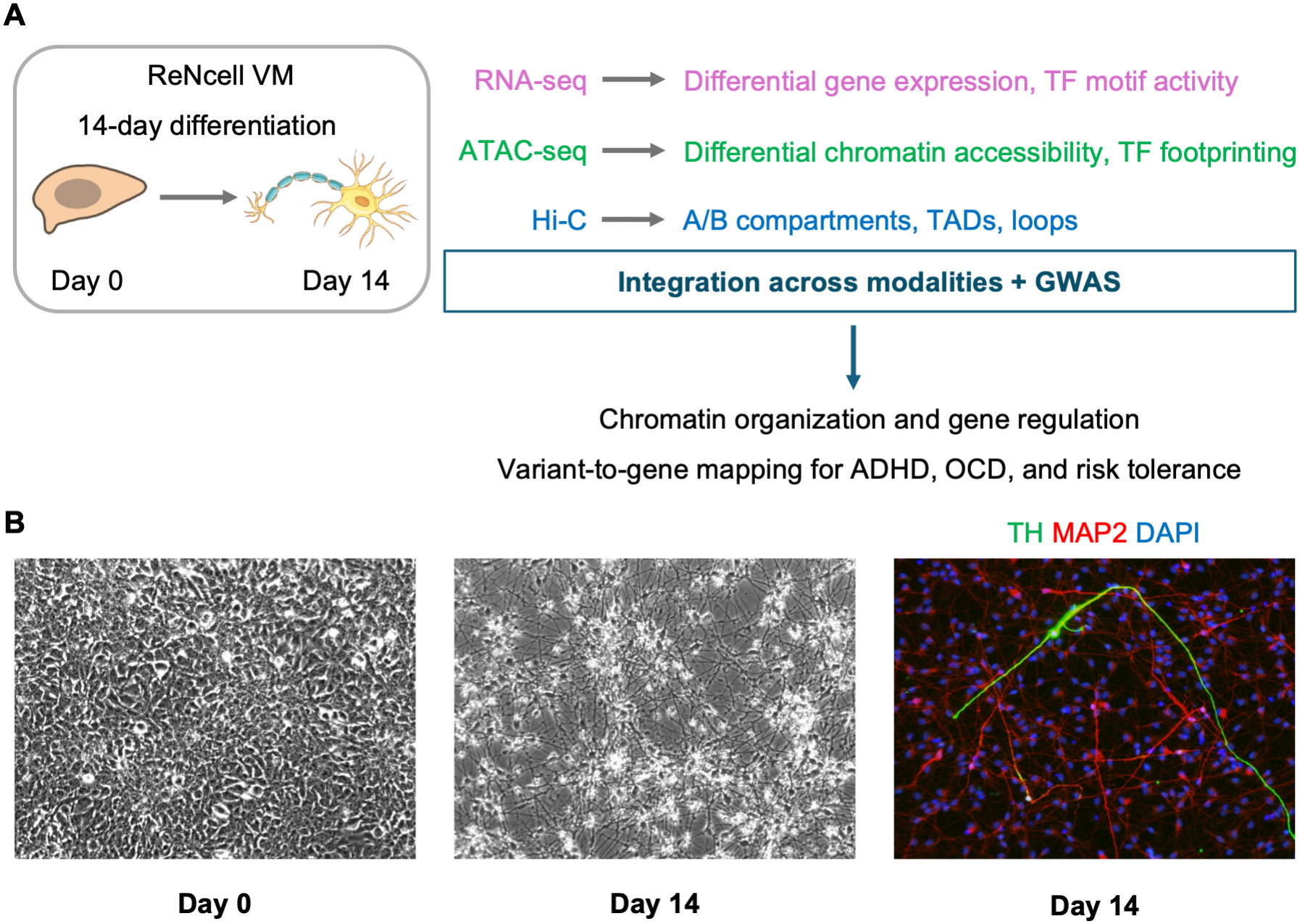
Overview of the study design and ReNcell VM differentiation. **(A)** Schematic of the experimental workflow. ReNcell VM cells were differentiated for 14 days and profiled at day 0 (undifferentiated) and day 14 (differentiated) using RNA-seq, ATAC-seq, and Hi-C. The resulting datasets were integrated with GWAS data to investigate gene regulation and perform variant-to-gene mapping. **(B)** Representative phase-contrast images of undifferentiated (day 0) and differentiated (day 14) ReNcell VM cells, illustrating the development of extensive neuritic processes during differentiation. Immunofluorescence staining of day 14 cells shows tyrosine hydroxylase (TH, green), microtubule-associated protein 2 (MAP2, red), and nuclei stained with DAPI (blue).

We performed bulk RNA-seq, ATAC-seq, and Hi-C in undifferentiated (day 0) and differentiated (day 14) ReNcell VM cultures to characterize changes in gene expression, chromatin accessibility, and 3D genome organization. These datasets were subsequently integrated with GWAS data to investigate gene regulation and prioritize candidate effector genes for ADHD, OCD, and risk tolerance.

### RNA-seq identifies a broad shift toward a neuron-like state

RNA-seq was performed on three biological replicates per condition. Principal component analysis (PCA) showed a clear separation between undifferentiated (day 0) and differentiated (day 14) ReNcell VM cells along PC1, which explained 75.1% of the variance (**Suppl. Fig. 1A**). Consistently, hierarchical clustering of pairwise Pearson correlations between samples revealed two distinct clusters corresponding to the differentiation states (**Suppl. Fig. 1B**). Differential gene expression analysis was performed with edgeR and visualized with a volcano plot (**Fig. 2A**). In total, 8,146 genes were differentially expressed (3,847 upregulated and 4,299 downregulated in differentiated vs. undifferentiated cells; FDR<0.05, |log2FC| > 1; **Suppl. Table 1**).

**Figure 2.**
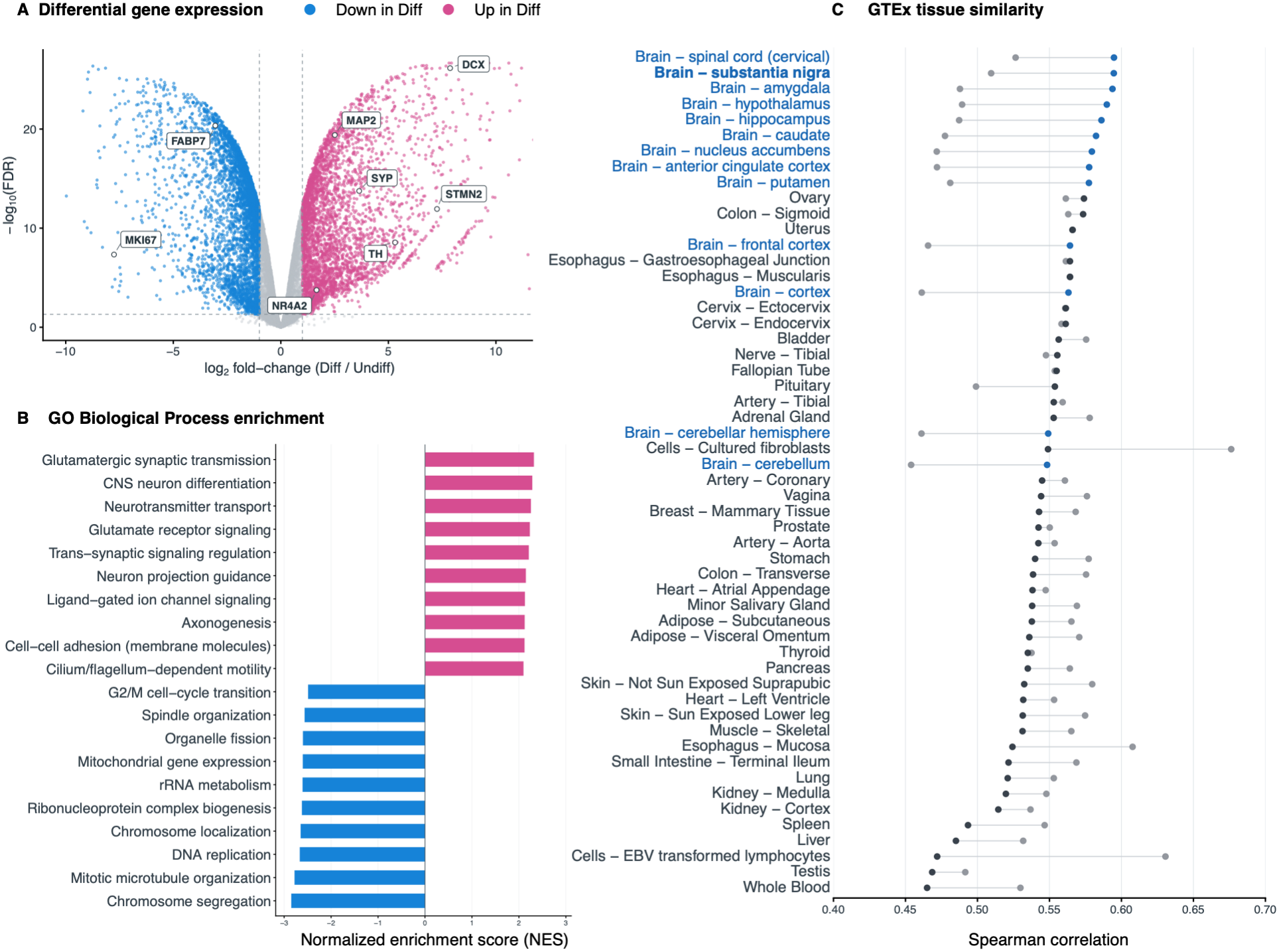
Transcriptomic changes associated with ReNcell VM differentiation. (A) Differential gene expression. Volcano plot of differential gene expression between differentiated (day 14) and undifferentiated (day 0) ReNcell VM cells (ReNcells). Genes meeting FDR < 0.05 and |log2FC| > 1 were considered differentially expressed. Genes upregulated following differentiation are shown in pink, those downregulated in blue, and non-differentially expressed genes in gray. Selected genes associated with neuronal differentiation (DCX, MAP2, STMN2, and SYP), dopaminergic-related features (TH and NR4A2), and neural progenitor proliferation (FABP7 and MKI67) are highlighted. Positive log2FC values indicate increased expression following differentiation. **(B) Gene Ontology enrichment analysis.** Gene Set Enrichment Analysis (GSEA) was performed on genes ranked by log2 fold change between differentiated and undifferentiated ReNcells. The 10 most positively and 10 most negatively enriched Gene Ontology (GO) Biological Process terms, ranked by normalized enrichment score (NES) within each direction, are shown. Positive NES values indicate enrichment among genes more highly expressed in differentiated cells, whereas negative NES values indicate enrichment among genes more highly expressed in undifferentiated cells. All displayed terms have FDR < 0.05. GO term labels were abbreviated for display; full Gene Ontology term descriptions and enrichment statistics are provided in Suppl. Table 1. **(C) Differentiation increases transcriptional similarity to human brain tissues.** Spearman rank correlations between median gene expression profiles of undifferentiated and differentiated ReNcells and 54 human tissues from GTEx v8, calculated across 15,751 matched genes. For each GTEx tissue, gray points indicate correlations with undifferentiated ReNcells, whereas correlations with differentiated ReNcells are shown in blue for brain tissues and black for non-brain tissues. Lines connect the two correlations for each tissue. Tissues are ranked by their correlation with differentiated ReNcells. Brain tissues are highlighted in blue, with substantia nigra emphasized in bold. Differentiation increased correlations with all 13 brain tissues, including substantia nigra (ρ = 0.595 versus 0.510).

As expected, differentiation was accompanied by robust induction of neuronal transcriptional programs. Genes associated with immature neuronal differentiation (DCX), neuronal morphology and neurite development (MAP2 and STMN2), and synaptic function (SYP) were significantly upregulated (**Fig. 2A**). Additional neuronal and synaptic genes, including SYN1, SNAP25, and SYT1, were also upregulated (**Suppl. Table 1**). In parallel, progenitor-associated genes such as FABP7, GLI1, and VIM, as well as cell-cycle genes including MKI67, RRM2, TOP2A, CDC20, and AURKB, were downregulated (**Fig 2A** and **Suppl. Table 1**), consistent with reduced proliferation during differentiation.

Differentiation was also accompanied by increased expression of genes associated with dopaminergic lineage specification, including TH and NR4A2 (NURR1), both highlighted in the volcano plot (**Fig. 2A**). LMO3 was also upregulated (**Suppl. Table 1**). These findings indicate the emergence of dopaminergic-related transcriptional features during differentiation. In addition, a prominent GABAergic transcriptional signature emerged, including GAD2, SLC6A1 (GAT1), SLC32A1 (VGAT), and interneuron-associated developmental regulators DLX5, DLX6, and DLX6-AS1 (**Suppl. Table 1**). We also observed increased expression of synaptic/receptor genes consistent with functional maturation, including GRIN1, GRIA2, and multiple GABA receptor subunits (e.g., GABBR2, GABRB3, GABRG3) (**Suppl. Table 1**).

To characterize biological processes associated with ReNcell VM differentiation, we performed Gene Set Enrichment Analysis (GSEA). Positively enriched GO Biological Process terms included “glutamatergic synaptic transmission”, “central nervous system neuron differentiation”, “neurotransmitter transport”, “glutamate receptor signaling”, “neuron projection guidance”, and “axonogenesis”. In contrast, negatively enriched terms included “chromosome segregation”, “DNA replication”, “ribonucleoprotein complex biogenesis”, “rRNA metabolic processes”, and “mitochondrial gene expression” (**Fig. 2B**). Overall, 109 positively and 94 negatively enriched GO terms met FDR < 0.05 (**Suppl. Table 1**). These results support a broad shift from proliferative progenitor-associated programs toward neuronal differentiation and synaptic specialization.

### Differentiation increases transcriptional similarity to human brain tissues, including substantia nigra

To assess the transcriptional similarity of ReNcell VM cells to human tissues, we compared gene expression profiles from undifferentiated and differentiated cells with median expression profiles from 54 tissues in the GTEx database ^9^ using Spearman rank correlations.

Differentiation increased correlations with all 13 brain tissues, with a median increase of 0.099 (**Fig. 2C**). Notably, substantia nigra, a ventral midbrain region consistent with the anatomical origin of ReNcell VM cells, was the second most highly correlated tissue following differentiation (Spearman ρ = 0.595, compared with 0.510 in undifferentiated cells). Together, these findings demonstrate that differentiation shifts the ReNcell VM transcriptome toward expression profiles characteristic of human brain tissues.

### Chromatin accessibility dynamics during neuronal differentiation

To investigate the regulatory landscape underlying ReNcell VM differentiation, we performed ATAC-seq in three biological replicates per condition on undifferentiated and differentiated cells. Peaks were called using MACS2, identifying 57,303 reproducible peaks (present in ≥2 of 3 replicates; see Methods) in undifferentiated cells and 115,543 in differentiated cells (**Suppl. Table 2**). Principal component analysis (PCA) of normalized peak counts revealed clear separation by differentiation status along PC1, which explained 87.1% of the variance (**Suppl. Fig. 2**).

A unified peak set was generated by taking the genomic union of MACS2 peaks called on pooled replicates for each condition (N = 332,249). After filtering low-abundance peaks using edgeR’s ‘filterByExpr’ function, 187,450 peaks were retained for differential testing. Peak counts were normalized using csaw’s loess-based offset approach ^10^.

Differential accessibility was assessed using edgeR quasi-likelihood testing. We identified 117,365 differentially accessible regions (DARs) at FDR < 0.05, of which 72,073 met a more stringent cutoff of FDR < 0.05 and |log2FC| ≥ 1 (37,563 more accessible in differentiated cells [Diff-open] and 34,510 more accessible in undifferentiated cells [Undiff-open]). The corresponding MA plot is shown in **Fig. 3A**, and full results are provided in **Suppl. Table 2.** Together, these results indicate that ReNcell VM differentiation is characterized by extensive, region-specific remodeling of chromatin accessibility, with substantial gains and losses across regulatory elements.

**Figure 3.**
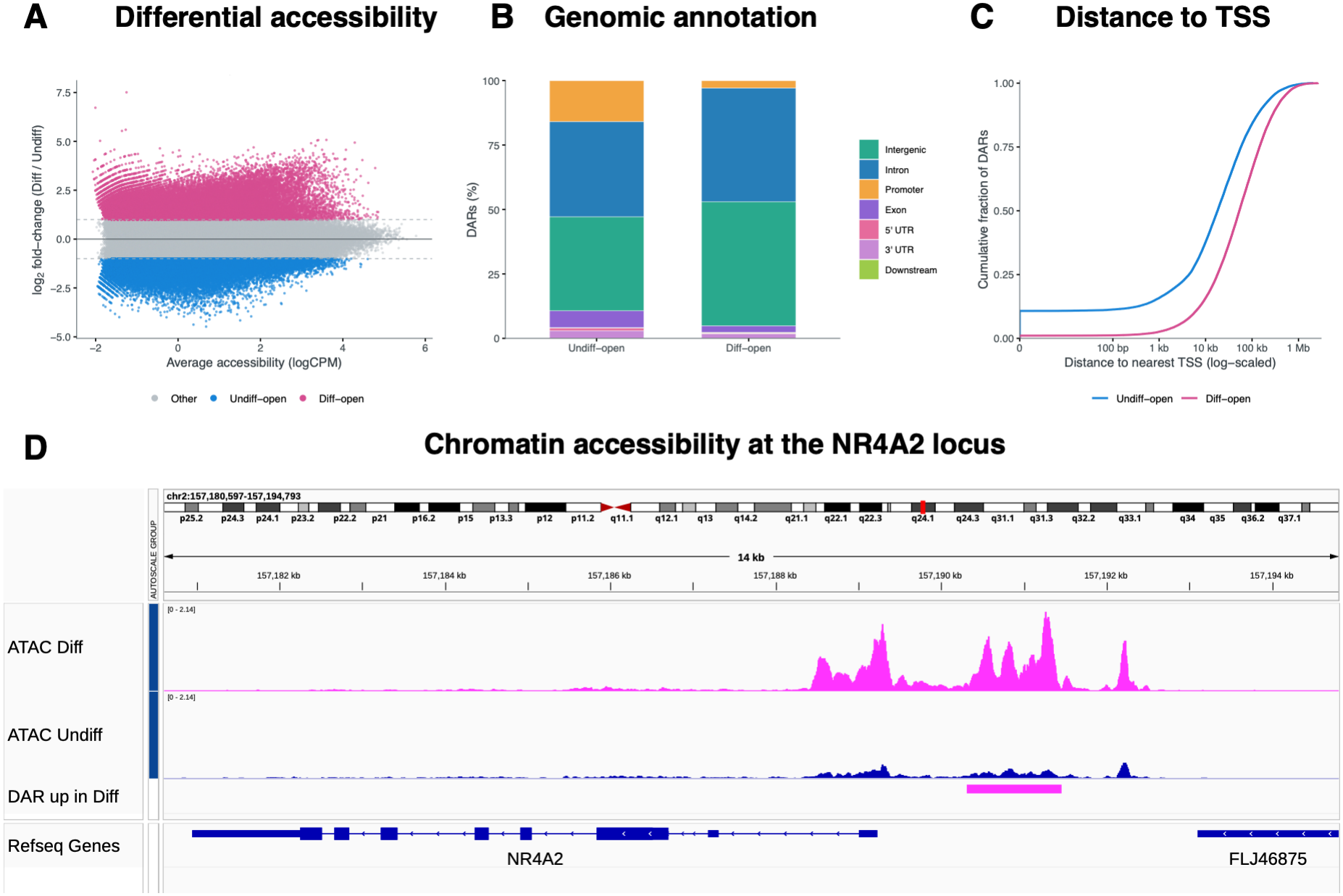
Chromatin accessibility remodeling during ReNcell VM differentiation. **(A)** MA plot showing differential chromatin accessibility between undifferentiated and differentiated ReNcell VM cells. The x-axis represents average log2 counts per million (logCPM), and the y-axis represents log2 fold-change (Diff/Undiff). Regions with significantly increased accessibility in differentiated cells (Diff-open) are shown in pink, whereas regions with increased accessibility in undifferentiated cells (Undiff-open) are shown in blue (FDR < 0.05 and |log2FC| ≥ 1). Remaining regions are shown in gray. **(B)** Genomic annotation of Undiff-open and Diff-open regions using ChIPseeker, showing the proportions of regions assigned to promoters, untranslated regions, exons, introns, and intergenic regions. Promoters were defined as −2 kb to +500 bp relative to transcription start sites (TSSs). Undiff-open regions were enriched at promoters compared with Diff-open regions (16.0% versus 2.9%; odds ratio = 6.25; χ² test, P < 1 × 10⁻¹⁶). **(C)** Cumulative distributions of absolute genomic distances from Undiff-open (blue) and Diff-open (pink) regions to the nearest annotated TSS, displayed on a log10(distance + 1) scale. Undiff-open regions were significantly closer to TSSs than Diff-open regions (median distance: 18.1 kb versus 53.3 kb; Kolmogorov–Smirnov test, P < 1 × 10⁻¹⁶). **(D)** IGV view of the *NR4A2* (*NURR1*) locus showing mean CPM-normalized ATAC-seq coverage averaged across three biological replicates per condition in undifferentiated (blue) and differentiated (pink) ReNcell VM cells, illustrating increased chromatin accessibility in the promoter region following differentiation. Tracks are displayed using identical y-axis scales. The highlighted region represents a significantly Diff-open DAR overlapping the *NR4A2* promoter (log2FC = 1.00; FDR = 1.06 × 10⁻¹⁷). Genomic coordinates correspond to hg19.

We next annotated DARs relative to genomic features using ChIPseeker. The genomic distribution differed markedly between Diff-open and Undiff-open regions (χ² test, P < 1 × 10⁻¹⁶; **Fig. 3B**). Diff-open regions were predominantly intergenic (48.1%) or intronic (44.0%), whereas Undiff-open regions were substantially more likely to overlap promoters (16.0% versus 2.9%; odds ratio = 6.25; promoters defined as −2 kb to +500 bp relative to the TSS). Consistent with this difference, Undiff-open regions were located closer to transcription start sites (TSSs) than Diff-open regions (median absolute distance, 18.1 kb versus 53.3 kb; KS test, P < 1 × 10⁻¹⁶; **Fig. 3C**). Despite this overall pattern, selected neuronal lineage-associated genes exhibited increased promoter accessibility following differentiation. For example, the *NR4A2* (*NURR1*) locus showed significantly increased accessibility at promoter/TSS-proximal regions in differentiated cells (**Fig. 3D**).

Together, these findings indicate that ReNcell VM differentiation involves extensive remodeling of chromatin accessibility, with gains preferentially occurring at distal genomic regions and losses more frequently affecting promoter-proximal regions.

### 3D genome reorganization during neuronal differentiation

Next, we profiled multi-scale 3D genome organization in undifferentiated and differentiated ReNcell VM cells using Hi-C (two biological replicates per condition) and analyzed chromatin architecture at three levels: A/B compartments, topologically associating domains (TADs), and chromatin loops. Replicates were highly concordant (HiCRep SCC = 0.98–0.99 across chr1–22 at 40 kb; similar at 4 kb).

#### A/B compartments

We first examined large-scale chromatin organization by identifying A (active) and B (inactive) compartments from Hi-C data at 40-kb resolution using cooltools ^11^. Compartment assignments were highly reproducible between replicates, with concordant classifications for 97.0% and 98.4% of jointly assigned genomic bins in undifferentiated and differentiated cells, respectively. Using merged replicates, A compartments encompassed 41.8% of the analyzed autosomal genome in undifferentiated cells and 43.7% in differentiated cells, whereas B compartments accounted for 46.2% and 44.1%, respectively. Of 72,036 genomic bins analyzed, 63,077 received valid compartment assignments in both conditions. Among these, 87.1% retained their compartment identity, while 7.5% switched from B to A and 5.4% from A to B upon differentiation (**Fig. 4A**). Together, these results indicate that large-scale A/B compartment organization is largely preserved during ReNcell VM differentiation, with a modest net shift toward A-like chromatin. Saddle plots further revealed preferential interactions within A and B compartments compared with interactions between compartments in both undifferentiated and differentiated cells (**Fig. 4B**). The broadly similar patterns across conditions indicate that compartmental segregation is largely maintained during differentiation.

**Figure 4.**
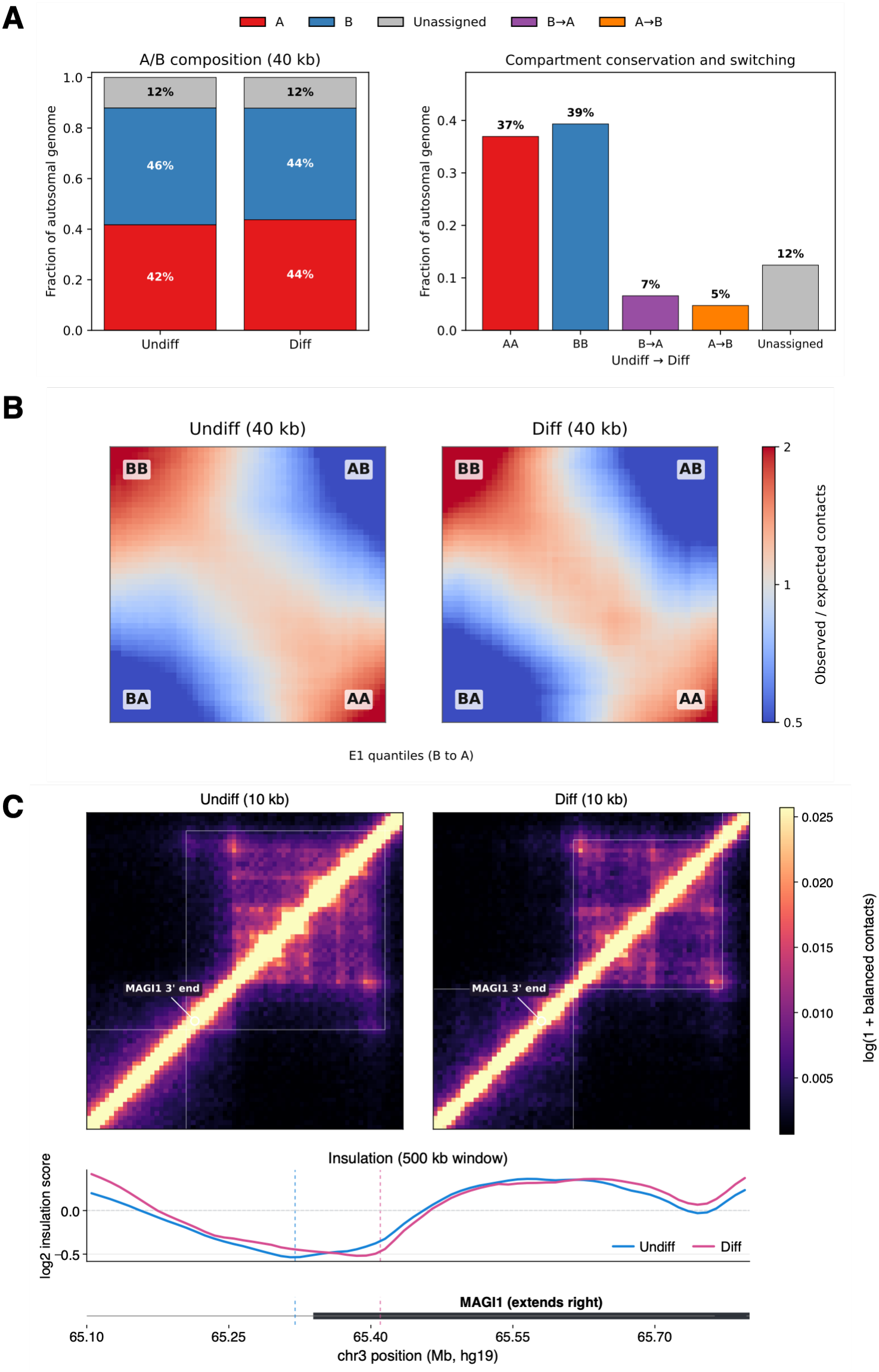
Three-dimensional chromatin organization during ReNcell VM differentiation. (A) A/B compartment composition and switching. Left: Proportion of the autosomal genome assigned to A (active), B (inactive), or unassigned compartments in undifferentiated and differentiated ReNcell VM cells, determined from Hi-C data at 40-kb resolution. Right: Distribution of genomic regions retaining their compartment identity (AA or BB), switching from B to A or A to B, or remaining unassigned between conditions. **(B) Compartment interaction patterns.** Saddle plots showing observed/expected Hi-C contact frequencies across A/B compartment eigenvector (E1) quantiles at 40-kb resolution in undifferentiated and differentiated cells. Both conditions exhibit preferential interactions within compartments (AA and BB) compared with interactions between compartments (AB and BA). **(C) Local TAD remodeling at the *MAGI1* locus.** Hi-C contact maps at 10-kb resolution showing chromatin organization at the *MAGI1* locus in undifferentiated and differentiated cells. Below, corresponding log₂ insulation-score profiles, calculated using a 500-kb window, illustrate an approximately 90-kb shift in the position of a called primary TAD boundary between conditions. Dashed vertical lines indicate the boundary positions. Genomic coordinates correspond to hg19/GRCh37.

#### TADs

Topologically associating domains (TADs) are self-interacting chromosomal domains, typically spanning hundreds of kilobases to ∼1 Mb, that help constrain enhancer–promoter communication ^12,13^. We computed hierarchical TAD structures on merged replicates per condition at 10 kb resolution using HiTAD ^14^. Differentiated cells showed a small increase in the number of domains relative to undifferentiated cells at the primary TAD level (4,902 vs. 4,709) and across sub-TAD levels 1–5 (**Suppl. Table 3**). Median domain lengths were highly similar between conditions (e.g., 320 kb in differentiated vs. 340 kb in undifferentiated for primary TADs; **Suppl. Table 3**), consistent with largely stable global domain organization across differentiation.

Despite this overall conservation, local changes in chromatin domain boundaries were observed, including at loci associated with neuronal biology. At the *MAGI1* locus, which encodes a scaffolding protein involved in neuronal signaling, comparison of 10-kb Hi-C contact maps and insulation profiles revealed an approximately 90-kb shift in the position of a called primary TAD boundary between undifferentiated and differentiated cells (**Fig. 4C**). At the *TH* locus, which encodes tyrosine hydroxylase, a key enzyme in dopamine biosynthesis, a boundary near the gene exhibited stronger insulation following differentiation, while its position remained largely conserved (**Suppl. Fig. 3**).

#### Chromatin loops

We next examined focal chromatin interactions using Mustache ^15^ and Fit-Hi-C ^16^ at 1-, 2-, and 4-kb resolutions. Fewer interactions were detected in differentiated than in undifferentiated ReNcell VM cells at all three resolutions (23,744 versus 34,633 at 1 kb; 151,220 versus 238,609 at 2 kb; and 552,948 versus 681,896 at 4 kb; **Suppl. Table 3**). The genomic distances between interacting regions were consistently greater in differentiated cells, with median distances of 308 versus 183 kb at 1-kb resolution, 304 versus 108 kb at 2-kb resolution, and 248 versus 100 kb at 4-kb resolution (**Suppl. Table 3**). Undifferentiated cells exhibited a greater proportion of short-range interactions, whereas longer-range interactions were relatively more abundant in differentiated cells. These findings indicate a differentiation-associated shift in the genomic distance distribution of detected chromatin interactions, consistent with previous studies demonstrating chromatin interaction remodeling during neuronal differentiation ^17,18^ and longer chromatin loops in human neurons relative to non-neuronal cells ^19^.

We next investigated differentiation-associated changes in chromatin contact strength using multiHiCcompare ^20^. At 4-kb resolution, 38,616 contacts between distinct genomic bins showed significant differences between undifferentiated and differentiated cells (FDR < 0.05, |log₂FC| > 1). Of these, 21,036 exhibited increased contact frequency following differentiation, whereas 17,580 showed decreased contact frequency (**Suppl. Table 4**). These findings indicate that differentiation is accompanied by changes in individual chromatin interaction strengths despite the relative conservation of higher-order genome organization.

#### Chromatin accessibility and promoter connectivity are associated with gene expression

To examine the relationship between promoter accessibility and gene expression, we integrated ATAC-seq and RNA-seq data and grouped genes according to the fraction of their promoter region overlapping open chromatin. Greater promoter accessibility was generally associated with higher gene expression in both undifferentiated and differentiated ReNcell VM cells, although this relationship became less pronounced at higher accessibility levels (**Suppl. Fig. 4A**). We next investigated the relationship between gene expression and the number of open chromatin regions (OCRs) connected to gene promoters through Hi-C interactions at 2-kb resolution. Genes with more promoter-connected OCRs generally tended to exhibit higher expression in both conditions, although considerable variability was observed (**Suppl. Fig. 4B**). Together, these findings suggest that gene expression is associated with both promoter accessibility and connectivity to accessible chromatin.

### Transcription factor analyses identify regulatory programs associated with neuronal differentiation

To characterize the transcriptional regulatory programs associated with ReNcell VM differentiation, we integrated transcription factor (TF) motif enrichment in accessible regulatory regions with TF gene expression and inferred regulatory activity. We first used the Bias-free Footprint Enrichment Test (BiFET) to identify TF binding motifs enriched in open chromatin regions (OCRs) overlapping gene promoters (−1.5 to +0.5 kb relative to transcription start sites) or connected to promoters through Hi-C interactions. This approach focused the analysis on accessible regions with potential roles in regulating gene expression.

BiFET identified 344 significantly enriched TF motifs in undifferentiated cells and 250 in differentiated cells, with all 250 also enriched in the undifferentiated state (**Suppl. Table 5**). Although the enriched motif sets overlapped extensively between conditions, expression of the corresponding TFs changed substantially during differentiation. Of the 344 enriched motifs, 226 could be assigned to individual TF genes expressed at ≥1 TPM in at least one condition and represented in our RNA-seq differential-expression analysis. Among these, 185 TFs were differentially expressed (FDR < 0.05), with 105 upregulated and 80 downregulated following differentiation (**Fig. 5A**; **Suppl. Table 5**).

**Figure 5.**
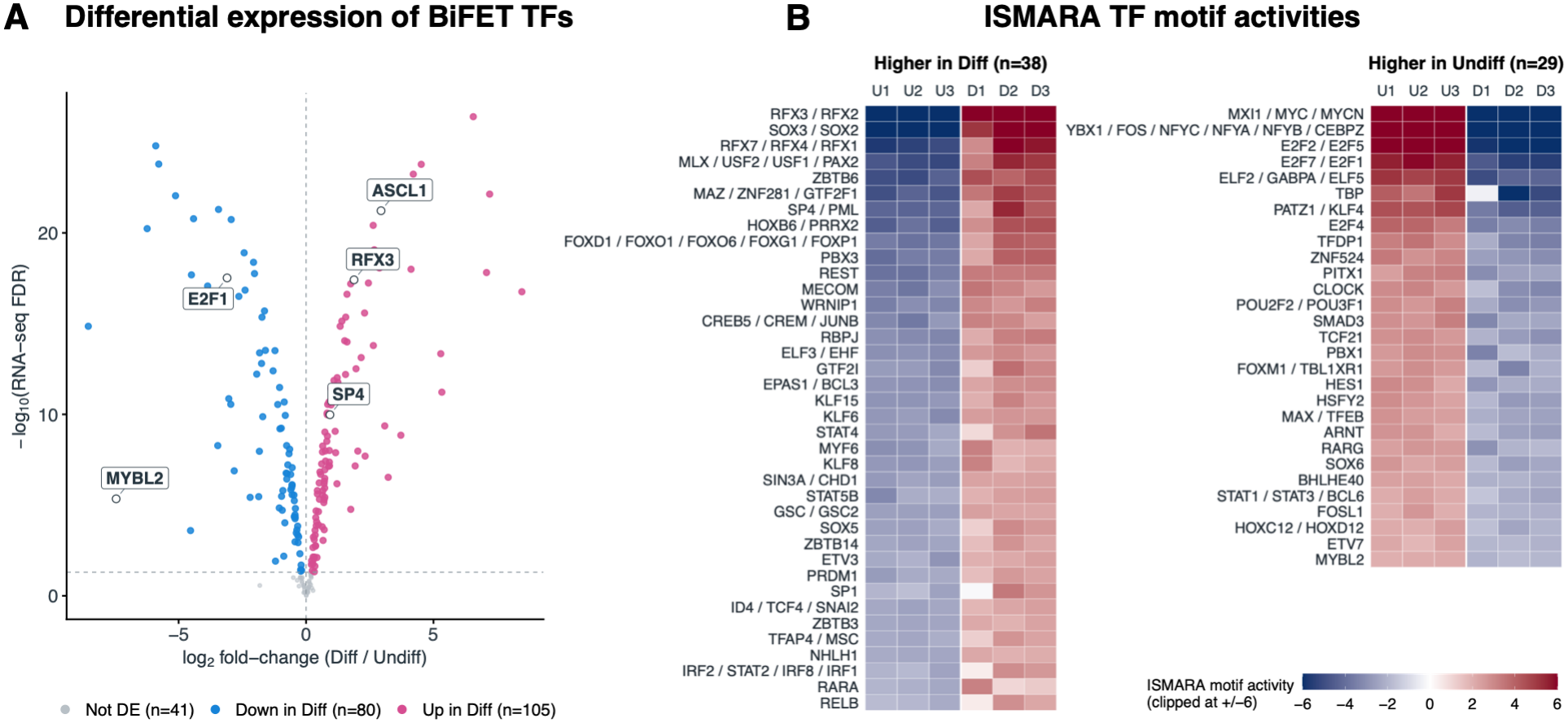
Transcription factor regulatory programs associated with ReNcell VM differentiation. (A) Integration of Bias-free Footprint Enrichment Test (BiFET) and RNA-seq results. Volcano plot showing differential expression of 226 transcription factors (TFs) whose binding motifs were significantly enriched by BiFET (FDR < 0.05 in at least one condition) and whose corresponding genes had mean expression ≥1 TPM. The x-axis represents RNA-seq log2 fold change (differentiated versus undifferentiated), and the y-axis represents −log10 RNA-seq FDR. Pink: TFs upregulated in differentiated cells; blue: TFs upregulated in undifferentiated cells; gray: TF not differentially expressed. Selected TFs associated with neuronal differentiation (ASCL1, RFX3, and SP4) or cell-cycle regulation (E2F1 and MYBL2) are labeled. The dashed horizontal line indicates RNA-seq FDR = 0.05. **(B) Heatmap of inferred TF motif activities obtained using Integrated Motif Activity Response Analysis (ISMARA)** of RNA-seq data from three biological replicates of undifferentiated and differentiated ReNcell VM cells. The heatmap includes 67 TF-associated motifs with ISMARA activity Z-scores >2, of which 38 exhibited higher inferred activity in differentiated cells and 29 in undifferentiated cells. Colors represent the inferred motif activity values, with the scale centered at zero and limited to ±6 for visualization. Some motifs represent binding specificities shared by multiple TFs.

TFs upregulated in differentiated cells included the neuronal regulators ASCL1, RFX3, and SP4, whereas the cell-cycle-associated TFs E2F1 and MYBL2 were more highly expressed in undifferentiated cells. These findings indicate that TFs associated with enriched regulatory motifs undergo substantial transcriptional changes as cells transition from a proliferative progenitor state toward neuronal differentiation.

To investigate whether these expression changes were accompanied by differences in inferred TF regulatory activity, we independently analyzed RNA-seq data using Integrated Motif Activity Response Analysis (ISMARA) ^21^. Among 499 TF-associated motifs evaluated, 67 showed activity Z-scores >2 (**Suppl. Table 6**). These motifs displayed distinct activity patterns between differentiation states (**Fig. 5B**). Motifs associated with MYC-family, E2F, and MYBL2 TFs showed higher inferred activity in undifferentiated cells, whereas RFX2/RFX3 and SP4/PML motifs showed higher activity following differentiation. These patterns were concordant with the differential expression of several corresponding TFs, including E2F1, MYBL2, RFX3, and SP4, supporting a coordinated transition from proliferation-associated to neuronal regulatory programs.

### 3D-informed variant-to-gene mapping prioritizes candidate effector genes for ADHD, OCD, and risk tolerance

Because most GWAS-associated variants are noncoding, we used ReNcell VM regulatory maps to nominate candidate effector genes for neuropsychiatric and behavioral traits linked to dopaminergic, GABAergic, and cortico-striato-midbrain circuitry. We analyzed GWAS loci from recent studies of attention-deficit/hyperactivity disorder (ADHD), obsessive-compulsive disorder (OCD), and risk tolerance ^1–3^.

We first investigated whether the regulatory landscape of ReNcell VM cells captured genetic signals associated with ADHD, OCD, and risk tolerance using stratified linkage disequilibrium score regression (S-LDSC). We assessed heritability enrichment across all open chromatin regions (OCRs) and three overlapping regulatory categories: promoter OCRs, enhancer OCRs connected to accessible promoters by Hi-C, and promoter–enhancer OCRs encompassing both sides of these interactions (**Fig. 6A**).

**Figure 6.**
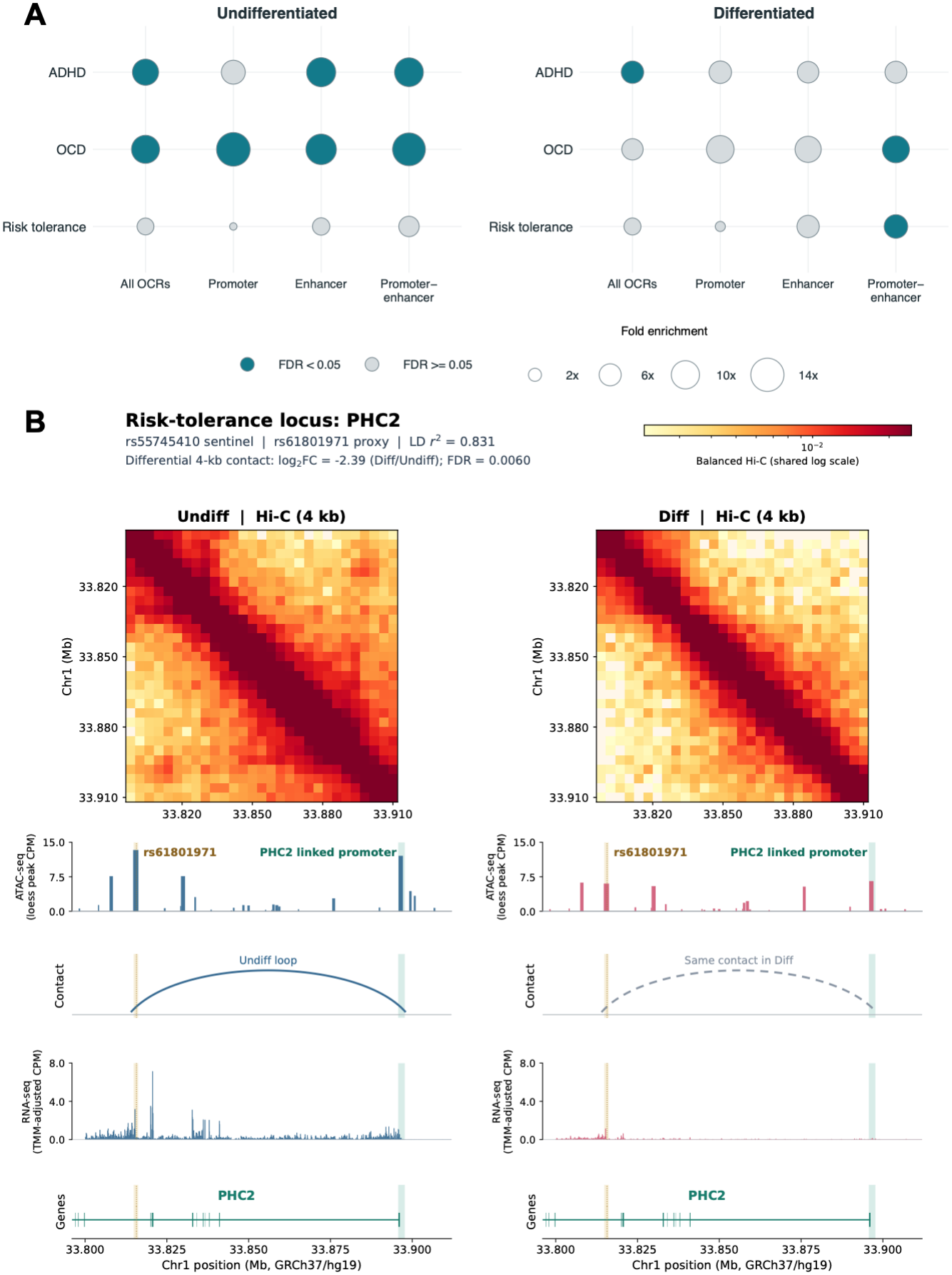
GWAS heritability enrichment and integrated variant-to-gene mapping in ReNcell VM cells. **(A)** Stratified linkage disequilibrium score regression (S-LDSC) analysis of GWAS heritability enrichment for attention-deficit/hyperactivity disorder (ADHD), obsessive-compulsive disorder (OCD), and risk tolerance in undifferentiated and differentiated ReNcell VM cells. Four overlapping open chromatin region (OCR) annotations were evaluated: all OCRs, promoter OCRs, enhancer OCRs connected to accessible promoters through Hi-C interactions, and promoter–enhancer OCRs comprising both sides of these interactions. Circle size represents fold enrichment, while teal and gray indicate significant (FDR < 0.05) and nonsignificant enrichment, respectively. P-values were adjusted using the Benjamini–Hochberg procedure across all 24 trait–annotation–differentiation-state combinations. **(B)** Integrated chromatin and transcriptional evidence at the risk-tolerance-associated *PHC2* locus. Undifferentiated (left) and differentiated (right) ReNcell VM cells are compared using, from top to bottom, balanced Hi-C contact maps at 4-kb resolution (shared logarithmic color scale), loess-normalized ATAC-seq peak abundance (CPM), chromatin contacts, TMM-normalized RNA-seq coverage (CPM), and *PHC2* gene annotations from GENCODE v19. The candidate variant rs61801971, in linkage disequilibrium with the risk-tolerance GWAS sentinel variant rs55745410 (r² = 0.83), overlaps an accessible chromatin region (yellow shading) connected to a *PHC2* promoter (green shading) through a Hi-C interaction identified in undifferentiated cells (solid arc). The corresponding contact in differentiated cells is indicated by a dashed arc but was not independently called as a loop. Contact frequency decreased significantly following differentiation, accompanied by reduced chromatin accessibility at the variant-containing OCR and linked promoter, as well as reduced *PHC2* expression, all statistically significant (FDR < 0.05). Genomic coordinates correspond to GRCh37/hg19.

All three traits showed significant heritability enrichment, but with distinct patterns across differentiation states. ADHD and OCD exhibited predominantly undifferentiated-cell enrichment patterns, whereas risk tolerance showed significant enrichment only in differentiated cells. ADHD heritability was enriched across all OCRs in both states, but significant enrichment in the individual regulatory categories was observed only in undifferentiated cells, including enhancer and promoter–enhancer OCRs (10.7- and 10.5-fold, respectively). Notably, OCD showed significant enrichment across all four OCR categories in undifferentiated cells, including promoter OCRs (14.4-fold) and promoter–enhancer OCRs (13.7-fold), whereas only promoter–enhancer OCRs were significantly enriched in differentiated cells (9.2-fold). In contrast, risk tolerance showed significant enrichment exclusively in promoter–enhancer OCRs from differentiated cells (6.9-fold).

Together, these findings reveal distinct patterns of GWAS heritability enrichment across ReNcell VM differentiation states, with ADHD and OCD showing predominantly undifferentiated-cell signals and risk tolerance showing significant enrichment only in differentiated cells. The enrichment observed in OCRs participating in promoter-associated chromatin interactions across all three traits further supports the utility of integrating chromatin accessibility with three-dimensional genome organization for interpreting genetic associations.

Motivated by these distinct patterns of heritability enrichment across differentiation states, we next performed variant-to-gene (V2G) mapping separately in undifferentiated and differentiated ReNcell VM cells. For each trait, sentinel GWAS variants were expanded to include proxy variants in linkage disequilibrium (r² > 0.8). Proxy variants overlapping ReNcell VM open chromatin regions (OCRs) were assigned to candidate target genes when their associated OCR contacted an annotated gene promoter through a Hi-C interaction. Analyses were performed using interactions identified at 1-, 2-, and 4-kb resolution.

Across ADHD, OCD, and risk tolerance, we identified 221 distinct SNP–gene links implicating 136 genes in undifferentiated cells and 139 links implicating 86 genes in differentiated cells (**Suppl. Table 7**). Most assignments implicated genes other than the nearest annotated gene: 191 of 221 (86.4%) in undifferentiated cells and 112 of 139 (80.6%) in differentiated cells, highlighting the importance of three-dimensional chromatin contacts for identifying candidate effector genes beyond those suggested by genomic proximity.

To further assess the regulatory support for these assignments, we examined accessibility of the linked promoter regions and expression of the corresponding target genes in each differentiation state. Promoters were considered accessible when at least one promoter transcript associated with the SNP–gene interaction overlapped a condition-specific reproducible ATAC-seq peak. Target genes were considered expressed when their mean RNA-seq abundance exceeded 1 TPM in the corresponding condition. These features were used to annotate and prioritize V2G assignments rather than to exclude links from the initial mapping. Overall, 144 links in undifferentiated cells and 77 in differentiated cells satisfied both criteria, implicating 84 and 50 candidate target genes, respectively, and 98 unique target genes across the two differentiation states.

Among the candidates supported by both promoter accessibility and expression were several genes with established roles in neuronal development and function. For ADHD, differentiated ReNcell VM cells implicated *SEMA6D*, involved in semaphorin signaling and neural development, and *PCDH17*, a protocadherin associated with neuronal connectivity. For OCD, candidates included *CTNND1*, a regulator of cell adhesion and cytoskeletal organization identified in both differentiation states, and *CELSR3*, involved in axon guidance and neuronal circuit formation, identified in undifferentiated cells. Risk-tolerance-associated candidates identified in differentiated cells included *AUTS2*, involved in neuronal migration and neurite outgrowth; *FOXP2*, a transcription factor regulating neuronal differentiation and speech- and language-related neural circuits; *LMO4*, a transcriptional cofactor involved in neuronal differentiation and circuit formation; and *ZDHHC14*, a palmitoyltransferase that regulates potassium channel localization and neuronal excitability. *EGR1*, a transcriptional regulator involved in neuronal activity-dependent responses, was linked to risk-tolerance-associated variants in both differentiation states.

These candidates combine evidence of accessible variant-containing regulatory regions, promoter contacts, target-gene expression, and accessibility of the contacted promoter. An additional 53 SNP–gene links involved expressed target genes whose Hi-C-linked promoters did not overlap reproducible ATAC-seq peaks. These included *ZDHHC5*, previously implicated in OCD ^2^, as well as *CUL3* and *STAG1*, identified in the risk-tolerance mapping, which have strong prior genetic associations with neurodevelopmental disorders and schizophrenia, respectively ^22,23^. Although the absence of detectable promoter accessibility weakens the regulatory support for these assignments, it does not necessarily indicate that the contacted promoters are inactive, as weak or cell-subpopulation-specific accessibility may escape detection by bulk ATAC-seq. Alternatively, expression of these genes may originate from promoters other than those contacted by the variant-containing OCRs. These candidates were therefore retained in the V2G map but considered to have weaker regulatory support.

To illustrate the integration of genetic, chromatin, and transcriptional evidence, we examined the risk-tolerance-associated *PHC2* locus (**Fig. 6B**). The candidate variant rs61801971 (r² = 0.83 with sentinel SNP rs55745410) overlaps an accessible chromatin region connected to an accessible *PHC2* promoter through a Hi-C interaction in undifferentiated ReNcell VM cells. This interaction was significantly reduced following differentiation (log₂FC = −2.39, FDR = 0.006), accompanied by decreased chromatin accessibility at both the variant-containing OCR (log₂FC = −1.14, FDR = 3.11 × 10⁻²²) and the linked *PHC2* promoter (log₂FC = −0.88, FDR = 2.15 × 10⁻¹⁵), as well as reduced *PHC2* expression (log₂FC = −1.75, FDR = 3.72 × 10⁻¹⁷). *PHC2* encodes a component of Polycomb Repressive Complex 1 (PRC1), which regulates developmental gene expression, and recent experimental evidence implicates PHC2 in maintaining neuronal subtype identity ^24^. Notably, the PHC2 locus has previously been implicated in shared genetic susceptibility to risk-taking behavior and bipolar disorder ^25^, supporting its relevance to the risk-tolerance phenotype investigated here. The variant-containing region also overlaps an alternative *PHC2* promoter, suggesting a potentially complex regulatory architecture involving promoter–promoter interactions.

Together, these findings demonstrate how integrating GWAS variation, chromatin accessibility, Hi-C interactions, and RNA-seq can prioritize candidate effector genes in a ventral midbrain-relevant cellular context. The resulting maps nominate genes supported by converging regulatory and transcriptional evidence, providing a resource for functional investigation of ADHD, OCD, and risk tolerance-associated loci.

## Discussion

In this study, we generated an integrated transcriptomic and regulatory genomic resource for undifferentiated and differentiated ReNcell VM cells and demonstrated its utility for prioritizing candidate effector genes at GWAS loci associated with neuropsychiatric and behavioral traits. ReNcell VM is an expandable human neural progenitor line derived from the ventral midbrain that can be differentiated using a straightforward culture protocol, providing a reproducible and experimentally tractable system. Building on earlier cellular and proteomic characterizations of this model ^6,8^, our analyses integrate RNA-seq, ATAC-seq, and high-resolution Hi-C to characterize transcriptional, regulatory, and three-dimensional genome changes during differentiation.

Differentiation was accompanied by a broad transition from progenitor and proliferation-associated transcriptional programs toward neuronal differentiation, synaptic organization, and neurotransmission. These changes included increased expression of dopaminergic-associated markers alongside a prominent GABAergic signature and greater transcriptional similarity to human brain tissues, including substantia nigra. ATAC-seq revealed extensive but nonuniform regulatory remodeling, with regions gaining accessibility after differentiation preferentially located in distal intronic and intergenic sequences, whereas regions more accessible in undifferentiated cells were more often promoter-proximal. At the level of three-dimensional genome organization, A/B compartment identity and overall TAD organization were largely conserved, while focal contact frequencies and the distribution of called loop distances changed. These observations suggest that neuronal differentiation involves substantial remodeling of local regulatory interactions within a broadly maintained higher-order chromatin framework.

The integration of TF motif enrichment, gene expression, and inferred motif activity provided complementary insights into the regulatory programs underlying ReNcell VM differentiation. By focusing on accessible promoter-associated regions, we identified candidate TF regulators and observed a coordinated shift from proliferation-associated to neuronal regulatory programs. An important future application of this resource will be to refine variant-to-gene mapping by identifying GWAS variants predicted to disrupt TF binding sites within promoter-connected regulatory elements, thereby providing insight into both the TFs potentially affected and the mechanisms through which these variants may regulate their target genes.

We demonstrated the utility of our integrated regulatory maps for interpreting noncoding genetic variation associated with ADHD, OCD, and risk tolerance. By intersecting GWAS-linked variants with accessible chromatin and promoter-associated Hi-C contacts, and evaluating promoter accessibility and target-gene expression, we prioritized candidate SNP–gene relationships for these traits. Notably, more than 80% of these links implicated genes other than the nearest annotated gene, highlighting the importance of chromatin contacts for V2G mapping. The enrichment of trait-associated heritability in accessible, promoter-connected regulatory regions further supported the relevance of these regulatory annotations. Differences in regulatory interactions and V2G assignments between differentiation states also underscore the importance of developmental context when interpreting noncoding genetic variation. At the risk-tolerance-associated *PHC2* locus, differentiation was accompanied by coordinated decreases in chromatin contact frequency, accessibility of the candidate SNP-containing region and PHC2 promoter, and *PHC2* expression, illustrating how convergent molecular evidence can help prioritize candidate regulatory variants, effector genes, and underlying mechanisms.

The recent release of a comprehensive cross-species basal ganglia atlas provides an important context for our findings ^26^. By characterizing gene expression, chromatin states, and three-dimensional genome organization across diverse cell populations, these resources can help identify the cellular contexts in which GWAS-associated variants may act. Conversely, experimentally tractable human models such as ReNcell VM provide opportunities to investigate and functionally test candidate regulatory mechanisms and the roles of implicated effector genes. Although ReNcell VM does not recapitulate the cellular diversity of the basal ganglia, its ventral midbrain origin makes it a potentially useful complementary model. Integration of these approaches could help bridge the gap between GWAS associations and their underlying biological mechanisms.

Several limitations warrant consideration. Differentiated ReNcell VM cultures are heterogeneous, with previous studies identifying neurons, astrocytes, and oligodendrocytes ^8^, while our transcriptomic data reveal both dopaminergic and GABAergic signatures. Because our analyses rely on bulk profiling, differentiation-associated changes may reflect both cell-intrinsic regulatory remodeling and changes in cellular composition. Future single-cell analyses, potentially integrated with human brain atlases, could help resolve cell-type-specific regulatory programs. Furthermore, the immortalized nature of ReNcell VM and the limited differentiation period restrict the extent to which this model recapitulates mature human midbrain neurons.

Finally, our V2G assignments are based on LD-expanded GWAS variants and chromatin contacts rather than systematic fine-mapping or functional validation. Thus, the nominated variants, effector genes, and regulatory mechanisms remain candidates requiring experimental confirmation.

In summary, this study provides an integrated regulatory genomic resource in a tractable human ventral midbrain-derived neural model. By combining chromatin architecture, accessibility, gene expression, and TF regulatory programs with GWAS data, this resource enables the prioritization of candidate regulatory variants, effector genes, and potential regulatory mechanisms, offering a path from genetic associations toward functional resolution of complex-trait loci.

## Methods

### Cell culture

The human neural progenitor cell line ReNcell VM was kindly provided by the laboratory of Dr. Elizabeth Bhoj at Children’s Hospital of Philadelphia (CHOP). Cells were grown in Matrigel (Corning Cat. No. 354234) coated plates using ReNcell growth media (DMEM/F12, Insulin, N2, Glutamax, NEAA, Sodium Pyruvate, Neurobasal media, B27, and Penicillin-Streptomycin) with EGF and FGF (20 ng/ml each). Cells were maintained at 37°C with 5% CO2. Cell media was changed every 2-3 days and cells were passaged when they reached ∼90% confluence. All experiments were conducted on cells between passage 8 and 20.

For differentiation, ReNcell VM were plated at 20,800 cells/cm^2^ density in Matrigel-coated plates. Cells were allowed to grow for 3 days before removal of growth factors (EGF and FGF) from media, and differentiation was completed in 14 days. Media was changed every 2-3 days.

### Immunofluorescence

ReNcell VM were plated on Matrigel-coated 8-chamber slides. Cells were rinsed with 1X PBS followed by fixation with 4% paraformaldehyde for 10 minutes at room temperature (RT). Cells were washed 3 times with PBS followed by permeabilization with a permeabilization buffer (PBS 1X, Triton X100 0.25%). Cells were blocked with a blocking buffer (PBS 1X, Triton X100 0.05%, BSA 2%) for 1 hour at RT. Cells were then exposed to primary antibodies (rabbit anti tyrosine hydroxylase, Pel Freez, P40101-50, 1:1000; mouse anti MAP2, Invitrogen, MA5-12823, 1:200) in blocking buffer overnight at 4°C. Cells were washed 3 times with washing buffer (PBS 1X, Triton X100 0.05%). Cells were exposed to secondary antibodies (goat anti rabbit Alexa 488 secondary antibody, Invitrogen, A11008, 1:400; goat anti mouse Alexa 568, Invitrogen, A11004, 1:400) in blocking buffer for 30 minutes at RT. Cells were washed 3 times with washing buffer and rinsed with 1X PBS before DAPI was applied in mounting media.

### Hi-C library preparation

Hi C libraries were prepared using the Arima-HiC Kit (Cat. No. A510008) following manufacturer’s instructions. We used four million cells for each Hi-C library. Hi-C libraries were sequenced in paired-end mode on an Illumina NovaSeq 6000 platform using the NovaSeq 6000 S4 Reagent Kit v1.5 (200 cycles).

### ATAC-seq library preparation

ReNcell VM cells were harvested with trypsin, and 50,000 cells per sample were lysed on ice using cold lysis buffer (10 mM Tris-HCl, pH 7.4, 10 mM NaCl, 3 mM MgCl₂, 0.1% IGEPAL CA-630). Cell nuclei were resuspended in a transposition reaction mix (2x TD Buffer (Cat. No. 20034197), Tn5 Transposase (Cat. No. 20034197), Nuclease Free Water). The transposition reaction was incubated at 37°C for 45 minutes followed by the addition of 10 μL of 3M Sodium Acetate. The samples were purified using a Qiagen MinElute Kit (Cat. No. 28204). The transposed DNA fragments were amplified and barcoded using NEBNext High-Fidelity 2x PCR Master Mix (Cat. No. M0541) and Nextera DNA CD indexes (Cat. No. 20018708). Amplified DNA was cleaned up using Beckman Coulter Ampure XP beads (Cat. No. A63881). DNA concentration was measured using high sensitivity DNA Qubit Assay. Library quality was checked using 2100 Bioanalyzer Instrument (Agilent Technologies). Libraries were sequenced on an Illumina NovaSeq 6000 platform with 50-bp paired-end reads.

### RNA-seq library preparation

RNA was extracted using the Qiagen RNeasy Mini Kit (Cat. No. 74104) following the manufacturer’s instructions. RNA quality was assessed using an Agilent 2100 Bioanalyzer, and only samples with RIN > 7 were retained. Ribosomal RNA was depleted using the QIAseq FastSelect Custom RNA Removal Kit (Cat. No. 333390) according to the manufacturer’s instructions. Strand-specific RNA-seq libraries were prepared using the NEBNext Ultra II Directional RNA Library Prep Kit (Cat. No. E7760S), and library quality was assessed using an Agilent 2100 Bioanalyzer. Libraries were sequenced on an Illumina NovaSeq 6000 using an SP flow cell with 100-bp paired-end reads.

### RNA-seq analysis

Paired-end FASTQ files were aligned to the human reference genome hg19 by STAR (v2.5.2b), and gene-level read counts were generated with htseq-count (v0.11.3) with parameter settings -f bam -r pos -s reverse -t exon -m union, using GENCODE v19 gene annotations. Gene features located on chromosome M or annotated as ribosomal RNAs were excluded from the final count matrix. Differential expression analysis was performed in R (4.5.1) using edgeR (4.6.3) ^27^. Raw gene counts were converted to counts per million (CPM), and genes with expression greater than 0.84 CPM in at least two samples were retained for analysis. The trimmed mean of M-values (TMM) method was used to calculate normalization factors. Principal component analysis and heatmap visualization of Pearson correlations between samples were performed using variance-stabilized normalized CPM values to assess sample clustering. Differential expression analysis was performed using the quasi-likelihood negative binomial generalized linear model approach implemented in edgeR (glmQLFit), with a design matrix containing differentiation status (∼0 + condition). Dispersion was estimated using estimateDisp, and differential expression between differentiated and undifferentiated cells was assessed using glmQLFTest. Robust empirical Bayes estimation was enabled, and the legacy quasi-likelihood method was used (robust = TRUE, legacy = TRUE). P values were adjusted using the Benjamini–Hochberg method. Differentially expressed genes (DEGs) were identified using a false discovery rate (FDR) < 0.05 and absolute log2 fold change > 1.

### Comparison with GTEx tissue transcriptomes

To assess transcriptional similarity between ReNcell VM cells and human tissues, we compared gene expression profiles from undifferentiated and differentiated ReNcell VM cells with median TPM profiles from 54 tissues in GTEx v8 ^9^. ReNcell VM TPM values were calculated from raw RNA-seq counts using GENCODE v19 gene lengths, and median expression across three biological replicates was calculated for each condition. After matching gene identifiers and symbols between datasets and removing duplicate gene symbols, 15,751 genes were retained. Spearman rank correlations were calculated between each ReNcell VM condition and each GTEx tissue across these matched genes.

### Gene Set Enrichment Analysis

Gene Set Enrichment Analysis (GSEA) was performed using WebGestalt 2024 with the Gene Ontology Biological Process noRedundant database. All 16,728 genes tested for differential expression were considered, irrespective of statistical significance, and ranked by log2 fold change (differentiated versus undifferentiated). Duplicate gene symbols were resolved by retaining the entry with the largest absolute log2 fold change, resulting in 16,703 unique gene symbols. Gene sets containing 5–2,000 genes were considered, and enrichment significance was assessed using 1,000 permutations and an FDR threshold of 0.05. For visualization, the 10 significant terms with the highest positive NES and the 10 with the most negative NES were selected.

### Hi-C analysis

Paired-end Hi-C reads from two biological replicates per condition were processed using HiCUP (v0.9.2), including read truncation at Arima restriction enzyme sites, alignment to the hg19 reference genome using Bowtie2 (v2.2.6), removal of invalid read pairs, and PCR duplicate filtering. The resulting BAM files were converted to PAIRS format using pairtools (v1.0.2) and pairix (v0.3.8). Hi-C contact matrices were generated using cooler (v0.9.3) at 1-, 2-, 4-, 10-, and 40-kb resolutions. Reproducibility between the two biological Hi-C replicates within each differentiation state was assessed using HiCRep ^28^, calculating stratum-adjusted correlation coefficients (SCCs) across autosomes (chromosomes 1–22) at 4- and 40-kb resolutions. Contact matrices were subsequently merged across biological replicates separately for undifferentiated and differentiated cells.

A/B compartments were identified at 40-kb resolution using the *eigs-cis* function in cooltools (v0.7.0) ^11^, with GC content calculated from the hg19 reference genome used to orient compartment eigenvectors. Analyses were performed on individual biological replicates and merged condition-level matrices to assess reproducibility and compare compartment organization between differentiation states. Genomic bins were classified as A or B compartments based on the sign of the compartment eigenvector, and compartment switching was assessed between conditions. Compartmental interaction patterns were evaluated using the *saddle* function in cooltools on merged-condition contact matrices, using E1 eigenvectors and distance-dependent expected contact frequencies calculated with *expected-cis*. Observed/expected contact frequencies were stratified into 50 E1 quantile bins spanning the 2nd–98th percentiles. Saddle plots for both conditions were displayed using a common logarithmic color scale.

Hierarchical topologically associating domains (TADs) were identified at 10-kb resolution using HiTAD (v0.4.5-r1) ^14^. Analyses were performed on individual biological replicates and merged condition-level contact matrices using default domain-calling parameters. Primary TADs and nested sub-TADs were characterized, and their numbers and genomic lengths were compared between differentiation states using the merged-condition results. To examine local chromatin insulation, diamond insulation scores were calculated from merged-condition Hi-C matrices at 10-kb resolution using cooltools with a 500-kb window. Log₂ insulation-score profiles were used to visualize differences in chromatin insulation and local boundary organization between conditions. Chromatin loops were identified from merged-condition Hi-C matrices at 1-, 2-, and 4-kb resolutions using Mustache (v1.3.2) ^15^ and Fit-Hi-C (v2.0.8) ^16^. Mustache was run with a P-value threshold of 0.1 (-pt 0.1). Fit-Hi-C was run using Knight–Ruiz normalization-derived bias values and the parameters -x intraOnly -p 2 -b 200 -v -U 5000000 -L 2 × bin size -tL 0.5 -tU 2. Fit-Hi-C interactions with FDR < 10⁻⁶ were retained and combined with Mustache interactions to generate a unified loop set for each condition and resolution. Chromatin loops were annotated to gene promoters using the *prom_bed* dataset from the parseIbed R package, with promoters defined as −1,500 to +500 bp relative to transcription start sites. Loop anchors were also intersected with open chromatin regions (OCRs) identified by ATAC-seq. A minimum overlap of 1 bp was required for promoter or OCR annotation. Interactions connecting a promoter at one anchor to an OCR at the opposite anchor were retained for downstream analyses.

Differential chromatin contact analysis between undifferentiated and differentiated cells was performed using multiHiCcompare (v1.6.0) ^20^ in R (v4.0.2). Contact matrices from individual biological replicates were converted to sparse format using HiCcompare::cooler2sparse. Interactions with zero counts in at least 80% of replicates (zero.p = 0.8), mean contact frequency below 5 (A.min = 5), or overlapping the hg19 cytogenetic blacklist (hg19_cyto) were excluded. Contact matrices were jointly normalized using cyclic loess, and differential interactions were identified using *hic_exactTest*. Interactions with FDR < 0.05 and |log₂FC| > 1 were considered significantly differential.

### ATAC-seq processing and peak calling

Paired-end ATAC-seq reads from three biological replicates per condition were processed using an ENCODE-based pipeline. Reads were aligned to the hg19 reference genome using Bowtie2 (v2.2.6; --mm --local -X 2000). Alignments were filtered using samtools (v1.9; -F 1804 -f 2 -q 30) to remove unmapped, improperly paired, secondary, duplicate, and low-quality reads. Duplicate marking was also performed using Picard MarkDuplicates (v2.23.3). Filtered BAM files were converted to tagAlign format using bedtools (v2.26.0), with read coordinates adjusted to account for Tn5 insertion offsets (+4 bp for the positive strand and −5 bp for the negative strand). Reads were pooled across replicates separately for undifferentiated and differentiated cells. Narrow peaks were called using MACS2 (callpeak; FDR < 0.01; --nomodel --extsize 150 --keep-dup all) on both pooled and individual replicate datasets. The 300,000 most significant peaks were retained, and peaks overlapping ENCODE blacklisted regions were excluded. Reproducible open chromatin regions (OCRs) were defined as pooled peaks overlapping peaks identified in at least two of the three biological replicates. These condition-specific reproducible OCRs were used for defining accessible regulatory regions and integrating ATAC-seq with Hi-C and GWAS data.

### ATAC-seq differential accessibility analysis

Differential chromatin accessibility between undifferentiated and differentiated ReNcell VM cells was assessed using edgeR, following an approach adapted from Reske et al. ^29^. A unified peak set was generated by merging overlapping MACS2 peaks called on pooled replicates from both conditions. ATAC-seq read counts were obtained for each region across the six biological samples, and low-abundance regions were filtered using edgeR’s filterByExpr function. Read counts were normalized using the loess-based normalization approach implemented in csaw ^10^ to account for systematic differences between samples. Principal component analysis was performed on log₂-transformed, loess-adjusted counts per million (CPM + 1) across all 187,450 peaks retained for differential accessibility analysis, with mean centering but without variance scaling. Differential accessibility was assessed using edgeR’s quasi-likelihood negative binomial generalized linear model framework, comparing differentiated with undifferentiated cells. P-values were adjusted for multiple testing using the Benjamini–Hochberg method. Regions with an FDR < 0.05 were considered differentially accessible, with an additional threshold of |log₂FC| ≥ 1 applied to identify regions with larger accessibility changes.

Differentially accessible regions (DARs) were annotated to genomic features using ChIPseeker, with promoters defined as −2 kb to +500 bp relative to transcription start sites (TSSs). Regions with increased accessibility in differentiated (Diff-open) and undifferentiated (Undiff-open) cells were compared for their genomic feature distributions and distances to the nearest TSS using chi-squared and Kolmogorov–Smirnov tests, respectively.

### ISMARA analysis

To infer transcription factor (TF) regulatory activity during ReNcell VM differentiation, RNA-seq data from three biological replicates per condition were analyzed using the Integrated System for Motif Activity Response Analysis (ISMARA; https://ismara.unibas.ch/mara/), as described by Balwierz et al. ^21^. ISMARA models gene expression based on predicted TF binding motifs in gene promoters and infers motif activities across samples. The analysis was restricted to TF-associated motifs, excluding microRNA-associated motifs. Of the 499 TF-associated motifs evaluated, 67 with Z-scores >2, indicating a substantial contribution to explaining gene expression variation, were retained for further analysis. Differentiation-associated activity patterns were examined by comparing the mean inferred motif activities between undifferentiated and differentiated cells.

### Integration of chromatin accessibility, promoter connectivity, and gene expression

Promoter accessibility was quantified as the fraction of each 2-kb promoter region (−1.5 to +0.5 kb relative to the transcription start site) overlapping ATAC-seq-defined open chromatin regions (OCRs), with values summarized across annotated promoters for each gene. Genes were grouped into 10% intervals of promoter openness. To assess promoter connectivity, Hi-C interactions identified at 2-kb resolution were intersected with gene promoters and OCRs, and the number of distinct OCRs connected to each gene promoter was calculated. Genes were grouped according to the number of promoter-connected OCRs (1–7 individually, 8–9, and ≥10). For each differentiation state, gene expression (mean TPM across three biological replicates) was compared across promoter accessibility and connectivity groups.

### Transcription factor binding-site enrichment analysis (BiFET)

To identify transcription factor (TF) binding footprints enriched in candidate regulatory open chromatin regions (OCRs), we used the Bias-free Footprint Enrichment Test (BiFET) ^30^. Analyses were performed separately for undifferentiated and differentiated ReNcell VM cells using Hi-C interactions identified at 1-, 2-, and 4-kb resolution, with 2-kb interactions used for the primary results. Target OCRs included (i) promoter OCRs, overlapping annotated promoters (−1,500 to +500 bp relative to the transcription start site), and (ii) promoter-connected OCRs, overlapping one anchor of a Hi-C interaction whose opposite anchor overlapped a promoter. Background OCRs comprised ATAC-seq peaks belonging to neither category. Promoter regions were annotated using ChIPseeker with the hg19 reference annotation (TxDb.Hsapiens.UCSC.hg19.knownGene and org.Hs.eg.db). Condition-specific MACS2 peaks called on pooled biological replicates were used to define target and background OCRs. ATAC-seq read counts were obtained using bedtools multicov and summed across the three biological replicates per condition, while GC content was calculated using bedtools nuc.

TF binding sites were predicted using TOBIAS ^31^ with motifs from the JASPAR 2024 CORE vertebrate database. Footprinting was performed separately for each condition using pooled ATAC-seq reads and a common set of merged accessible regions. Sites classified as bound by TOBIAS were used as input to BiFET. Enrichment of predicted TF binding sites in target versus background OCRs was assessed using BiFET’s calculate_enrich_p function, accounting for differences in ATAC-seq read counts and GC content. P-values were adjusted using the Benjamini–Hochberg method separately for each condition and Hi-C resolution, with FDR < 0.05 considered significant. Significantly enriched motifs from either condition were matched to individual TF genes with available RNA-seq differential-expression results. TFs with mean expression ≥1 TPM in at least one condition were retained, and differential expression was defined as RNA-seq FDR < 0.05. Motifs representing TF complexes or lacking an unambiguous gene assignment were excluded from this integration.

### Stratified linkage disequilibrium score regression (S-LDSC)

Stratified linkage disequilibrium score regression (S-LDSC) ^32^ was performed using LDSC (v1.0.1) to assess enrichment of GWAS heritability for attention-deficit/hyperactivity disorder (ADHD), obsessive-compulsive disorder (OCD), and risk tolerance in ReNcell VM open chromatin regions (OCRs). GWAS summary statistics were obtained from published meta-analyses of ADHD ^1^, OCD ^2^, and general risk tolerance ^3^. For ADHD, we used the combined iPSYCH, deCODE, and PGC meta-analysis. For OCD and risk tolerance, we used publicly available summary statistics excluding 23andMe participants, with the risk-tolerance dataset comprising UK Biobank and replication cohorts. Summary statistics were processed using LDSC’s munge_sumstats.py program. Analyses were performed separately for undifferentiated and differentiated cells.

Four functional OCR annotations were generated for each differentiation state using reproducible ATAC-seq peaks: (i) **all OCRs**, comprising all reproducible accessible regions; (ii) **promoter OCRs**, comprising OCRs overlapping annotated gene promoters from GENCODE v19; (iii) **enhancer OCRs**, comprising OCRs overlapping one anchor of a Hi-C interaction whose opposite anchor overlapped both an annotated promoter and a reproducible OCR; and (iv) **promoter–enhancer OCRs**, comprising enhancer OCRs together with the corresponding OCRs at the promoter-containing anchors of these interactions. Hi-C interactions identified at 1-, 2-, and 4-kb resolution were included in the construction of the interaction-based annotations. Separate BED files were generated for each OCR category and differentiation state.

For each functional annotation, SNP annotation files were generated using LDSC’s make_annot.py and the European-ancestry 1000 Genomes Phase 3 reference panel. Annotation-specific LD scores were calculated using ldsc.py (--l2) with a 1-cM LD window, retaining LD-score output for HapMap3 SNPs. Partitioned heritability analysis was performed using ldsc.py (--h2), including each ReNcell OCR annotation together with the 97 functional annotations of the baselineLD_v2.2 model and accounting for overlapping annotations (--overlap-annot). Standard HapMap3 regression weights and European reference allele frequencies were used. The 1000 Genomes reference files and baselineLD_v2.2 annotations were obtained from https://zenodo.org/records/7768714, and the HapMap3 SNP list from https://zenodo.org/records/7773502. All analyses used the hg19/GRCh37 genome assembly.

Heritability enrichment estimates and associated P-values were extracted from the LDSC partitioned-heritability results for each ReNcell OCR annotation. Enrichment P-values were adjusted for multiple testing using the Benjamini–Hochberg procedure across all 24 combinations of three GWAS traits, four OCR annotations, and two differentiation states. The 97 baselineLD_v2.2 annotations were included as covariates in the regression but were not treated as separate hypotheses in this multiple-testing correction. An FDR < 0.05 was considered statistically significant.

### Variant-to-gene mapping

To identify candidate effector genes at GWAS loci associated with attention-deficit/hyperactivity disorder (ADHD), obsessive-compulsive disorder (OCD), and risk tolerance, we integrated GWAS variants with ReNcell VM chromatin accessibility, Hi-C interactions, and gene expression data. GWAS sentinel variants were obtained from published association studies ^1–3^ and expanded to include variants in linkage disequilibrium (LD; r² > 0.8) using TOP-LD ^33^ (http://topld.genetics.unc.edu) with the European reference population. All analyses were performed using the hg19/GRCh37 genome assembly. Variant-to-gene (V2G) mapping was performed separately in undifferentiated and differentiated ReNcell VM cells. Candidate regulatory variants were identified by intersecting GWAS proxy SNP coordinates with condition-specific reproducible open chromatin regions (OCRs) identified by ATAC-seq. These variant-containing OCRs were then intersected with chromatin interactions identified by Hi-C at 1-, 2-, and 4-kb resolution. SNPs were assigned to candidate target genes when their overlapping OCR intersected one anchor of a Hi-C interaction, and the opposite anchor overlapped an annotated gene promoter (−1,500 to +500 bp relative to the TSS). SNP-containing OCRs could be distal regulatory elements or promoter-overlapping regions, thereby allowing both distal element–promoter and promoter–promoter interactions to contribute to V2G assignments. Promoter annotations were obtained from GENCODE v19.

To assess additional regulatory support for the V2G assignments, we evaluated promoter accessibility and target-gene expression in each differentiation state. A linked promoter was considered accessible if at least one annotated promoter associated with the SNP–gene interaction overlapped a condition-specific reproducible ATAC-seq peak. Target genes were considered expressed when their mean RNA-seq abundance exceeded 1 TPM in the corresponding condition. These annotations were used to prioritize candidate SNP–gene relationships supported by both promoter accessibility and gene expression.

To determine whether the nominated effector genes corresponded to the nearest genes, we calculated the minimum genomic distance between each candidate SNP and annotated gene bodies using GENCODE v19, including protein-coding and noncoding genes. Variants located within a gene body were assigned a distance of zero, and genes sharing the minimum distance were considered equally nearest. A V2G assignment was classified as non-nearest when the implicated gene did not correspond to any of the nearest annotated genes.

## ACKNOWLEDGEMENTS

We thank Dr. Elizabeth Bhoj at Children’s Hospital of Philadelphia (CHOP) for providing the ReNcell VM cell line. We thank the CHOP High Throughput Sequencing Core for next-generation sequencing services. This work was supported by the National Human Genome Research Institute of the National Institutes of Health (R35 HG011959 to A.C). J.B.F. was supported by the National Science Foundation Graduate Research Fellowship Program (NSF GRFP) under Fellowship No. 2023355341. Any opinions, findings, and conclusions or recommendations expressed in this material are those of the author(s) and do not necessarily reflect the views of the National Science Foundation.

## DATA AVAILABILITY

Raw and processed RNA-seq, ATAC-seq, and Hi-C data generated in this study will be made publicly available through the NCBI Gene Expression Omnibus (GEO) upon publication of the peer-reviewed manuscript. Custom scripts used for data analysis and integration will be made available on GitHub upon publication.

## AUTHOR CONTRIBUTIONS

J.B.F. performed the experiments and prepared the genomic libraries, with contributions from N.T. to cell culture, differentiation, and immunofluorescence. J.B.F., S.M.L., and A.C. performed computational analyses and prepared the figures. J.B.F. and A.C. interpreted the results and wrote the manuscript. A.C. conceived the study, secured funding, and supervised the research. All authors reviewed and approved the final manuscript.

