## Supplementary Figures for "“Multiomic profiling of ReNcell VM differentiation reveals regulatory genome remodeling and prioritizes candidate effector genes for neuropsychiatric and behavioral traits”"

### Corresponding author: Alessandra Chesi (alessandra.chesi@pennmedicine.upenn.edu)


#### SUPPLEMENTARY FIGURES

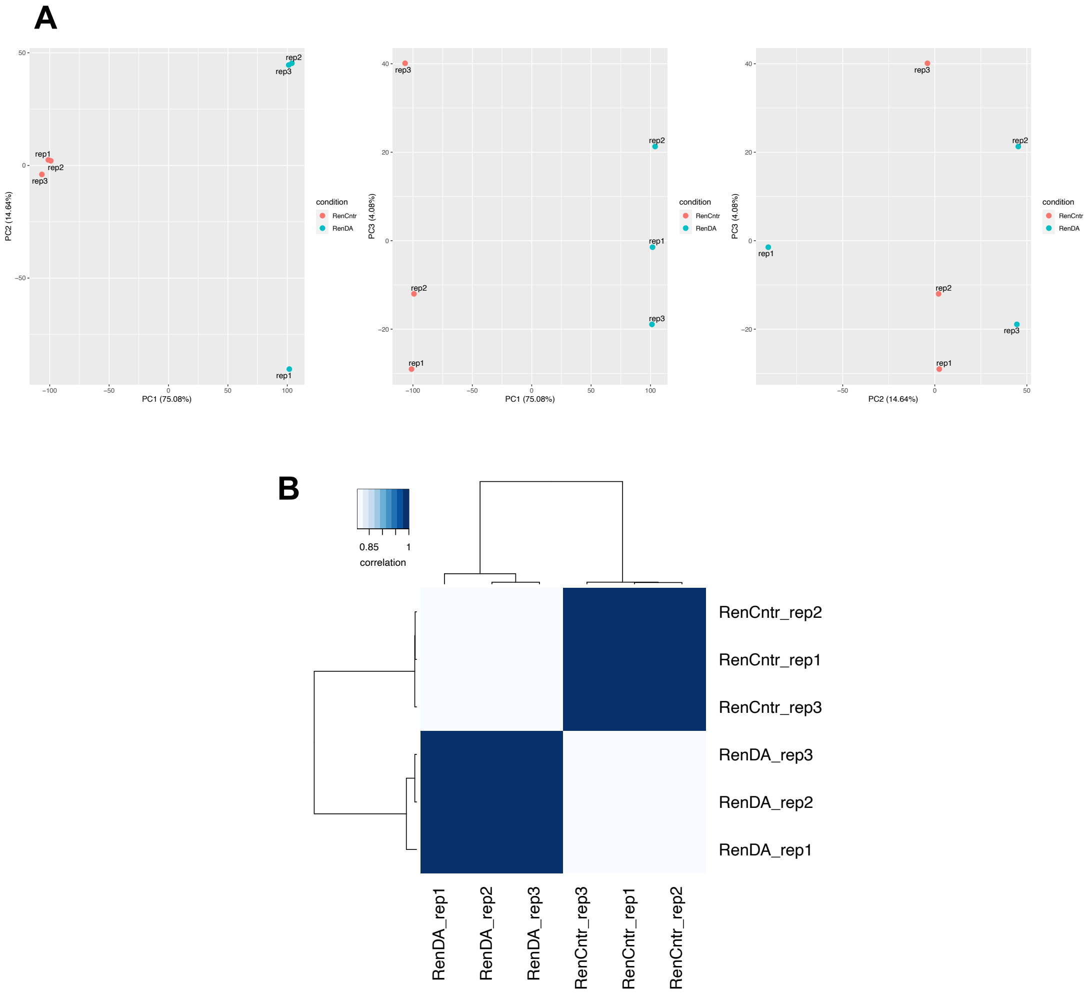



**Supplementary Figure 1. RNA-seq sample clustering and reproducibility during ReNcell VM differentiation. (A**) Principal component analysis (PCA) of variance-stabilized, normalized RNA-seq expression values from three biological replicates of undifferentiated (RenCntr, pink) and differentiated (RenDA, turquoise) ReNcell VM cells. Pairwise plots of the first three principal components are shown. PC1, PC2, and PC3 explain 75.08%, 14.64%, and 4.08% of the total variance, respectively. Samples separate primarily by differentiation status along PC1. (**B)** Hierarchically clustered heatmap of pairwise Pearson correlation coefficients calculated from variance-stabilized, normalized RNA-seq expression values across genes retained after expression filtering. Samples cluster according to differentiation status, with strong correlations among biological replicates within each condition.

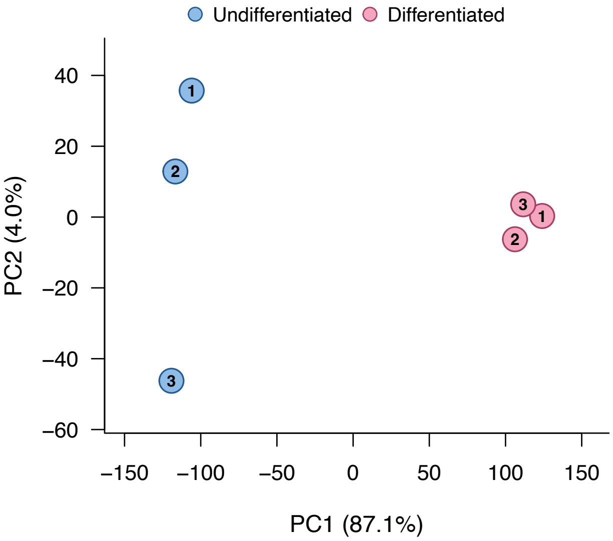


**Supplementary Figure 2. Principal component analysis of chromatin accessibility profiles in ReNcell VM cells.** PCA was performed on loess-normalized, $log_2$-transformed ATAC-seq peak counts across the 187,450 regions retained for differential accessibility analysis. Undifferentiated (blue) and differentiated (pink) samples separated along PC1, which accounted for 87.1% of the total variance. Numbers indicate individual biological replicates (n = 3 per condition).

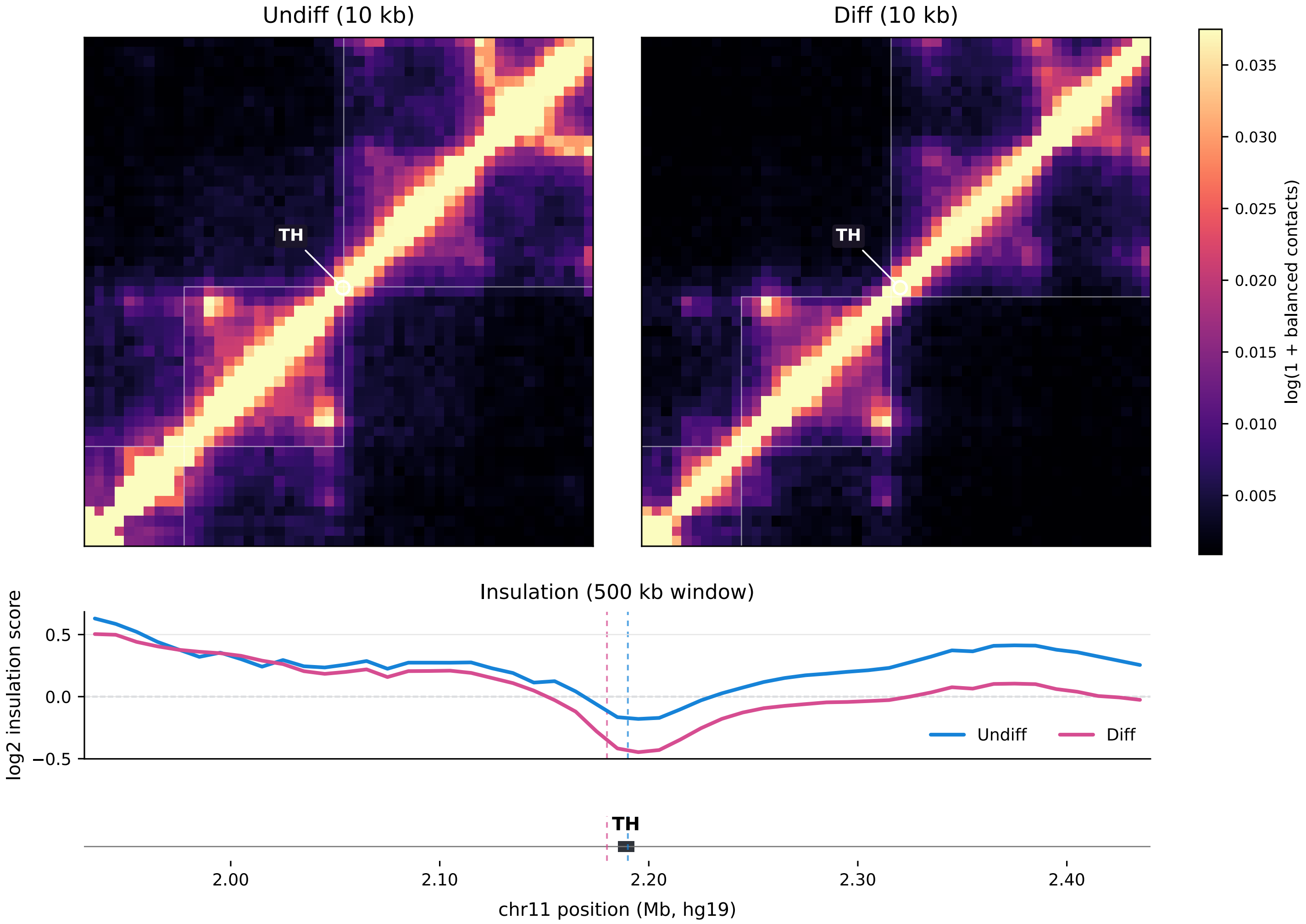


**Supplementary Figure 3. Differentiation-associated changes in chromatin insulation at the *TH* locus.** Hi-C contact maps at 10-kb resolution showing chromatin organization at the *TH* locus in undifferentiated (left) and differentiated (right) ReNcell VM cells, displayed using a common color scale. White outlines indicate primary TADs identified by HiTAD. Below, corresponding $\log_2$ insulation-score profiles, calculated using a 500-kb window, show stronger insulation at a boundary near the *TH* gene following differentiation, while the boundary position remains largely conserved. Dashed vertical lines indicate the called boundary positions in undifferentiated (blue) and differentiated (pink) cells. Missing bins in the contact maps were interpolated for visualization only. Genomic coordinates correspond to hg19/GRCh37.

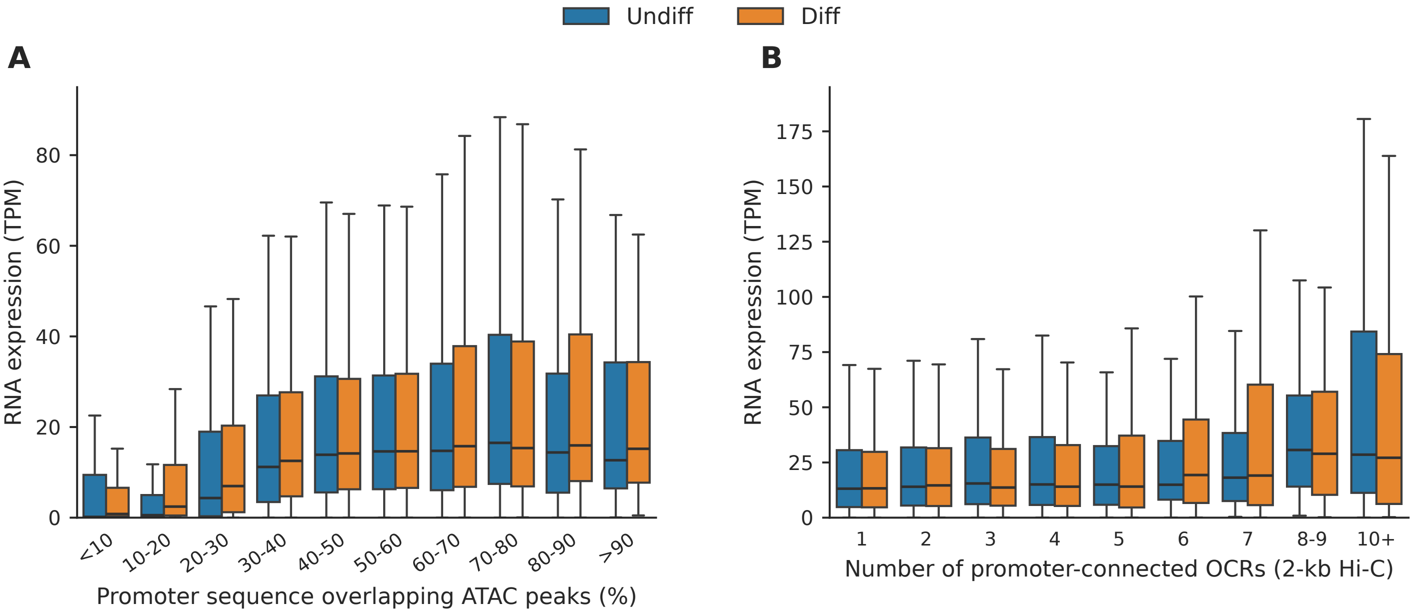


**Supplementary Figure 4. Association of promoter accessibility and chromatin connectivity with gene expression in ReNcell VM cells. (A)** Distribution of gene expression (TPM) across bins of promoter accessibility in undifferentiated (Undiff) and differentiated (Diff) ReNcell VM cells. Promoter accessibility was calculated as the fraction of the annotated promoter region (−1,500 to +500 bp relative to the transcription start site) overlapping ATAC-seq-defined open chromatin regions. Genes were grouped into 10-percentage-point bins. **(B)** Distribution of gene expression (TPM) according to the number of open chromatin regions (OCRs) connected to gene promoters through Hi-C interactions at 2-kb resolution. Genes were grouped by the number of connected OCRs (1–7, 8–9, or ≥10). In both panels, boxes indicate the interquartile range, horizontal lines indicate medians, and whiskers extend to 1.5 times the interquartile range. Outliers are not shown. Blue indicates undifferentiated cells and orange indicates differentiated cells.
